# Cell-to-Cell Mechanical Heterogeneity Reproduces Age-Dependent Changes in Retinal Epithelial Architecture

**DOI:** 10.64898/2026.12.10.772968

**Authors:** Soumyadipta Ray, Joseph Bean, Seham Ebrahim, Dipjyoti Das, Lishibanya Mohapatra

## Abstract

The retinal pigment epithelium (RPE) loses its regular, near-hexagonal packing with age, becoming increasingly heterogeneous in cell size and shape, but the physical origin of this age-associated disorder remains unknown. In particular, it is unclear whether changes in average cellular mechanical properties or cell-to-cell variability in these properties drive tissue-scale disorder. We address this question by combining morphometric analysis of young and aged human RPE with a bead–spring model of epithelial monolayers, in which the mean and variance of individual cell-scale mechanical parameters, including junctional contractility and intracellular pressure, can be independently tuned. Image analysis of published data reveals broader distributions of cell area and perimeter, together with reduced packing order, in aged relative to young human RPE. In simulations, increasing the variance of mechanical parameters while keeping their means fixed is sufficient to reproduce this geometric heterogeneity, whereas changing the means alone cannot capture it. We further show that different sources of mechanical variability leave distinct signatures in tissue-scale organization. By combining cell-scale and tissue-scale morphological measures, we constrain the possible mechanical origins of the heterogeneity observed in aged human RPE and identify variability in junctional contractility as its dominant contributor. Our findings identify cell-to-cell variation in junctional mechanics as a potential physical mechanism linking molecular-scale heterogeneity to age-associated disorder in epithelial tissue architecture.

## INTRODUCTION

Age-related macular degeneration (AMD) is a leading cause of vision loss among older adults and is associated with progressive deterioration of the retinal pigment epithelium (RPE), a monolayer of support cells essential for retinal health^1–3^. In young human RPE, cells form a regular, honeycomb-like architecture; with age and in AMD, this organization progressively deteriorates as some cells enlarge, become irregularly shaped, and lose junctional organization^4–8^ (Fig. 1A, reproduced from Bhatia et al.^4^). This altered cellular morphology has been proposed as a potential biomarker of AMD^9^. Importantly, deterioration of RPE architecture compromises its ability to function as a polarized barrier and support layer for photoreceptors, disrupting waste clearance, trophic-factor secretion, and outer blood-retinal barrier integrity^1,2,10^. Despite the importance of these age-associated changes, the mechanisms driving progressive alterations in RPE cell shape, packing, and tissue organization remain poorly understood.

**Figure 1.**
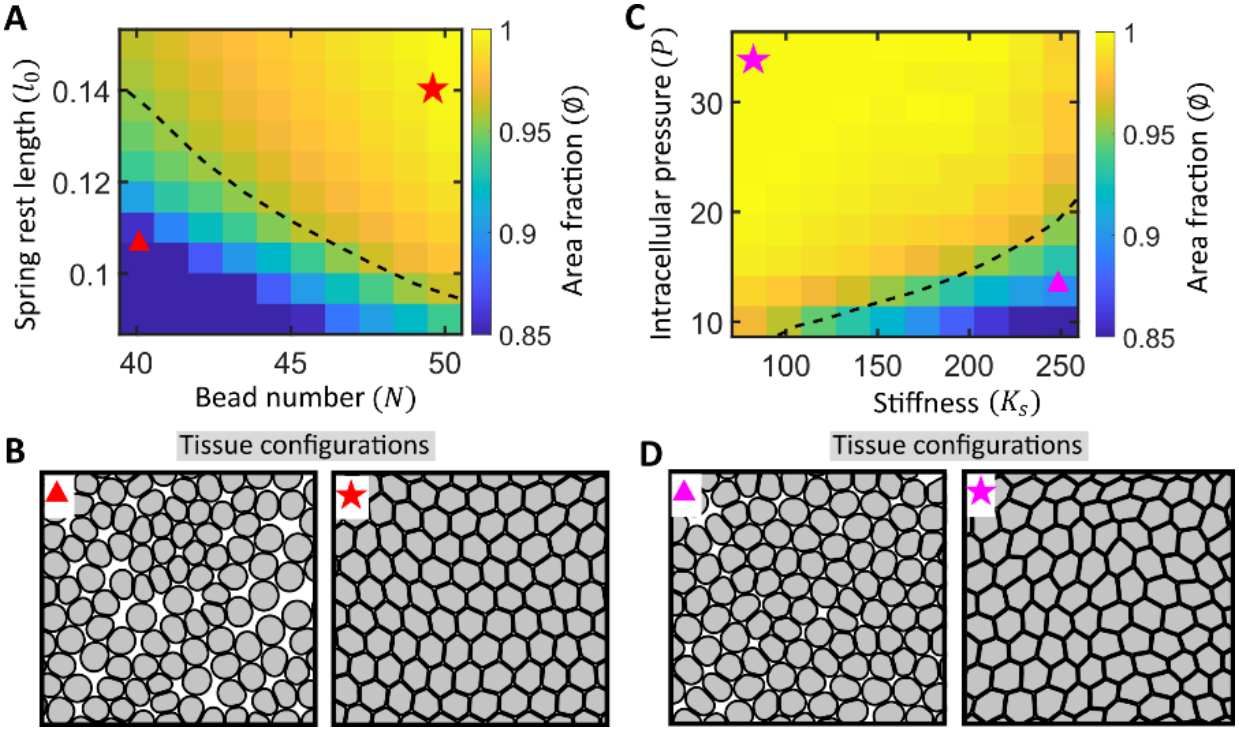
Model predicted parameter space for tissue confluency. We define the ranges for stable and confluent tissue formation measuring the area fraction (∅), in the spaces spanned by the model parameters: spring rest length (*l*_0_) and bead number (*N*) (A) and intracellular pressure (*P*) and spring strength (*K_s_*) (C). Sample tissue configurations are shown in the non-confluent (indicated by ‘triangle’) and the confluent (indicated by ‘star’) regimes corresponding to the panel A (B), and panel C (D). The black dashed line in A and C distinguishes the non-confluent and confluent regime using the condition ∅ ≥ 0.95. Model parameters: *K_s_* = 120, *P* = 25 (panels A-B); *l*_0_ = 0.14*, N* = 50 (panels C-D). Other parameters: see Table S1.

A critical but underexplored determinant of epithelial architecture is junctional mechanics^11–13^. The apical junctional complex mechanically couples neighboring RPE cells, coordinating tissue geometry with barrier function. Non-muscle myosin II (NMII), a junctional protein, generates contractile forces at cell-cell junctions^14^ through spatially organized contractile units, or “mini-sarcomeres”, that regulate junctional tension and help maintain epithelial cell shape and packing^15,16^. Recently NMII has been shown to regulate anisotropic cell tension and affect hexagonal packing of mouse lens meridional row cells^17^. Thus, changes in junctional proteins could provide a potential molecular mechanism through which changes in contractility could influence RPE architecture^17^. Importantly, aging may alter not only the abundance and organization of these junctional proteins but also their distribution across individual cells. Whether increasing cell-to-cell variability in junctional mechanics contributes to the progressive heterogeneity of RPE architecture remains largely unexplored. More broadly, epithelial architecture emerges from the interplay between several mechanical properties, including cellular contractility, intracellular pressure, and cell-cell adhesion^18–21^. Aging-associated changes in any of these properties, as well as increasing variability across individual cells, could contribute to tissue-level disorganization. However, their individual contributions and relative importance are difficult to disentangle experimentally in intact tissue.

Experimentally addressing these questions is challenging because human RPE data across different stages of aging and disease progression remain limited. Mathematical modeling offers a complementary approach to investigate the physical mechanisms underlying age-associated tissue remodeling and test hypotheses that are difficult to examine experimentally. From a theoretical perspective, much of our understanding of epithelial tissue organization comes from relatively regular tissue morphology, such as the Drosophila wing disc^18,22^, germ band^19^ or MDCK monolayer^23,24^, where cells exhibit relatively uniform sizes and regular packing arrangements. In contrast, aging RPE exhibits pronounced heterogeneity in cell area, shape, and spatial organization (Fig. 1A). This raises a fundamental question: can changes in cellular mechanical properties drive the emergence of variability in tissue architecture?

Current computational approaches to epithelial tissue mechanics broadly include self-propelled particle (SPP) models and models that represent cells as extended objects. SPP models typically describe cells as interacting soft particles and have been extensively used to investigate density- and motility-driven jamming transitions and collective cell migration^25–28^. However, because they represent cells primarily through their centres of mass, they cannot adequately capture cell-shape deformations and interfacial rearrangements in confluent tissues. In contrast, extended-cell approaches, including vertex^29–35^ and self-propelled Voronoi (SPV)^36–38^ models, deformable particle models^39–41^, cellular Potts models^42–44^, and phase-field models^45,46^,explicitly account for cell geometry and have provided important insights into tissue organization, and collective dynamics. Most of these frameworks employ energy-based descriptions of cell mechanics. For example, vertex and SPV models typically define cellular energy in terms of deviations of cell area and perimeter from their preferred values. However, these approaches involve different modeling constraints: Classical vertex and SPV models represent cell boundaries as shared interfaces between neighboring cells, without explicitly resolving subcellular mechanical structures. Cellular Potts models are constrained by their underlying lattice discretization, which can limit the accuracy of cell-boundary representation. Phase-field and other continuum-based approaches, in turn, generally require additional assumptions to explicitly connect subcellular mechanical components and parameters to tissue-scale organization.

In this work, our goal is to establish a direct, explicit connection between junctional mechanical properties, cell-scale structural organization, and emergent tissue architecture. Here, we develop a physics-based, active bead–spring framework^21,47^ that bridges particle-based dynamics with deformable, spatially extended cell architectures to investigate how cellular contractility, cell–cell adhesion, intracellular pressure, and their associated cell-to-cell variability shape RPE tissue organization. Neighboring cells in our model are not constrained to share common edges, allowing relative cellular displacements, shape changes, and naturally shaped cell–cell interfaces. Importantly, the model incorporates a mesoscopic cortical architecture composed of discrete mechanical units that represent accumulation sites of junctional proteins, thereby providing a link between molecular-scale mechanical properties and tissue-scale morphology. The model allows us to independently modulate the mean values and cell-to-cell variability of parameters corresponding to distinct mechanical forces and investigate their effects on tissue morphology.

We hypothesize that different sources of cell-to-cell mechanical variability produce distinct signatures in tissue-scale organization, which we quantify using the bond-orientational order parameter and neighbor-number distributions. By comparing model predictions at both the cell and tissue scales with available images of young and aged human RPE that we analyze using ML based approach, we aim to constrain the mechanical sources of heterogeneity underlying age-associated changes in tissue architecture. More broadly, this framework establishes a connection between molecular-scale mechanical changes and emergent tissue architecture, providing a means to identify mechanical origins of altered tissue morphologies in aging and disease.

## RESULTS

### A mechanistic model to investigate age effects in Human RPE

To quantify age-associated properties of RPE, we analyze published data^4,5^ using ML-based segmentation pipeline^48^, quantifying the cell-level features^48–50^, including apical area and perimeter. Here we take published RPE images^4,5^ from two groups: young (< 45 years old) and aged (> 70 years old) human (Fig. 1A). Our analysis of human RPE images reveals age-associated broadening of cell-area and perimeter distributions (Fig. 1B, C), indicating increased heterogeneity in tissue architecture.

To understand how heterogeneity in RPE architecture emerges from the combined effects of cell-scale mechanical properties, such as junctional contractility, number of junctional protein units per cell, and intracellular pressure, we develop a two-dimensional active bead–spring model of cells, forming epithelial monolayers based on our previous modeling work^20,21,47^. Combining the features of cell-shape based^18,30,36^ and particle based^25,28^ models, we represent each cell as a closed loop of *N* beads connected by elastic springs (Fig. 1D). The beads provide a coarse-grained representation of junctional protein accumulation sites along the cell periphery, acting as force integrators. The spring stiffness *K_S_* and spring rest length *l*_0_, capture the effective contractile activity associated with the abundance and spatial organization of the junctional proteins, respectively. Here, each bead experiences radially outward cytoplasmic pressure (*P*) and tangential tension from adjacent springs. Beads belonging to neighboring cells interact through two short-range forces: cadherin-mediated adhesion and volume-exclusion repulsion. Notably, the beads are modelled as Active Brownian Particles (ABP) that captures active cellular behavior. Neighboring cells are not constrained to share common edges, allowing relative cellular displacements, shape changes, and naturally evolving cell–cell interfaces.

Further, we incorporate cell-to-cell variability in the cell-scale parameters *l*_0_, *N*, *K_S_*, and *P*, where for each cell we choose the parameter value from a Gaussian distribution with a fixed mean and tuneable standard deviation *σ*. This allows us to independently control the mean and variability of each mechanical parameter and systematically investigate their contributions to cell shape, cell size, and emergent tissue geometry (Fig. 1E).

We begin by systematically exploring biologically relevant ranges of number of accumulation sites of junctional proteins (*N*), junctional protein-mediated contractility (*K_S_*, *l_o_*), and intracellular pressure (*P*) in our tissue model. For each parameter combination, we determine the range of the parameters where, the tissue remains stable and confluent resembling physiologically relevant epithelial architectures. We first measure the tissue confluency in terms of area fraction (∅) (see SI text), within the space spanned by the tuneable model parameters, including number of accumulation sites (*N*), spring rest length (*l*_0_), pressure (*P*), and spring stiffness (*K_S_*) (Fig. 2). We observe that our model produces a variety of configurations at different confluency level, starting from lower (∅∼0.85) to fully confluent (∅∼1) tissue structure in the 2D parameter space by varying two of the above parameters (Fig. 2A, C). There are significant amounts of cell-cell gaps in the lower confluent regime and cell shapes are mostly elliptic, whereas the observed cell shapes are mostly polygonal with no visible cell-cell gaps in the fully confluent states (Fig. 2B, D). We identify the confluent tissue state by the threshold in area fraction ∅ ≥ 0.95 (dashed boundary line distinguishing the non-confluent and confluent phases in Fig. 2A, C). Notably, the measured packing fraction in-vivo zebrafish tissue^41,51^ is ∼0.9, and packing of rigid disks in a purely honeycomb pattern yields packing fraction ∼0.91, indicating epithelial tissue packed with deformable cells can reach even higher packing fraction^23^. Thus, for all the subsequent analyses, we choose the model parameters to be in the confluent regime (Fig. 2) as a physiologically relevant condition.

**Figure 2.**
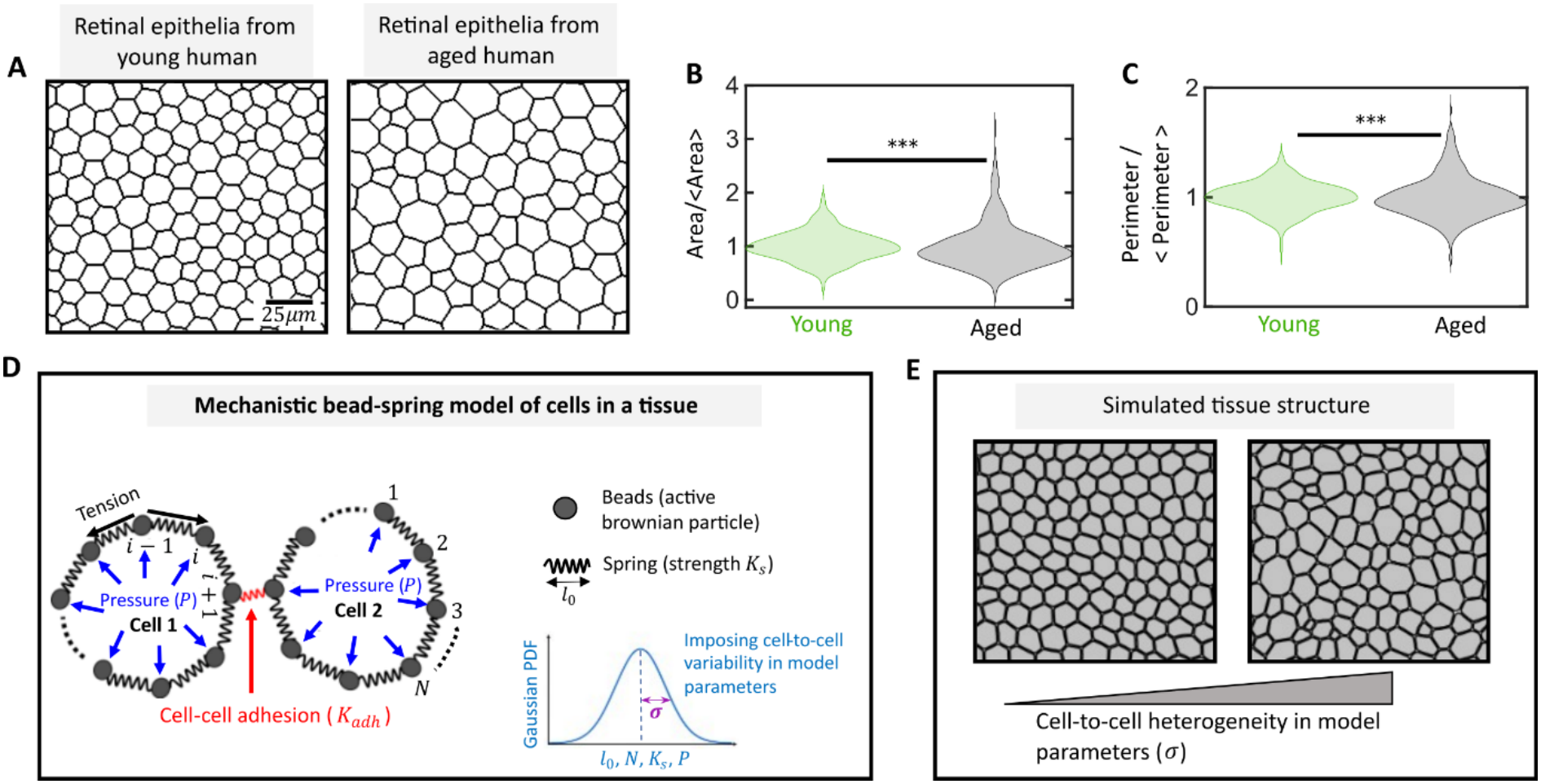
Mechanistic model to describe age-related changed in human Retinal Pigment Epithelium (RPE). (A) RPE images from young and aged humans, adapted from Bhatia et al.^4^, and Ach et al.^5^, with significant broadening in (B) normalized area and (C) perimeter distribution as the tissue ages. (D) Mechanistic bead-spring model of cellular force balance with cell-scale mechanical parameters and their variability over different cells. Beads are a coarse-grained representation of the junctional proteins that act as force integrators with the associated contractility (*l*_0_, *K_s_*) with other cellular forces such as intracellular pressure (*P*), and adhesion (*k_ad_*_ℎ_). The amount of cell-to-cell variability in the mechanical parameters is determined by σ, the standard deviation of the Gaussian variability. (E) Emergent heterogeneity in simulated tissue structure arising from cell-cell variability in mechanical parameters. Number of cells analyzed: n=684 (young) and n=430 (aged) (B-C). *p* values are determined from the two-sample Kolmogorov Smirnov test (ks-test) (*** *p* < 0.005).

### Cell-to-cell variability in mechanical parameters reproduces age-associated broadening of cell area and perimeter distributions in tissue model

We first investigate whether changes in the average values of cell-scale mechanical parameters alone are sufficient to reproduce the increased heterogeneity observed in RPE tissue architecture. Remarkably, varying the mean values of the mechanical parameters (spring stiffness *K_S_*, spring rest length *l*_0_, number of accumulation sites *N*, and intracellular pressure *P* uniformly across all cells, without introducing cell-to-cell variability, has negligible effects on the broadening of cell-area and cell-perimeter distributions (Fig. S2). This suggests that changes in average cellular mechanics alone cannot account for the observed geometric heterogeneity.

We next investigate how cell-to-cell variability in individual mechanical parameters contributes to tissue-scale geometric heterogeneity. We introduced variability by assuming gaussian distribution associated with each mechanical parameter with tunable standard deviation *σ*. We varied the value of *σ* from 0 to qualitatively study the resulting effect on cell area and perimeter distributions. We find that increasing standard deviation in both spring rest length *l*_0_ and number of accumulation sites *N* independently leads to heterogeneous tissue geometry (Figs. 3A and 3D), quantified by the broadening of normalized cell-area and cell-perimeter distributions (Fig. 3). In contrast, variability in spring stiffness *K_s_* and intracellular pressure *P* had relatively little effect on tissue geometry (Fig. S3). Thus, our simulations suggest two possible mechanical sources that drive broadening of cell area and perimeter distributions: variability in spring rest length (*σ_l_*_0_), which serves as a proxy for junctional protein-mediated contractility, and variability in the number of accumulation sites (*σ_N_*).

**Figure 3.**
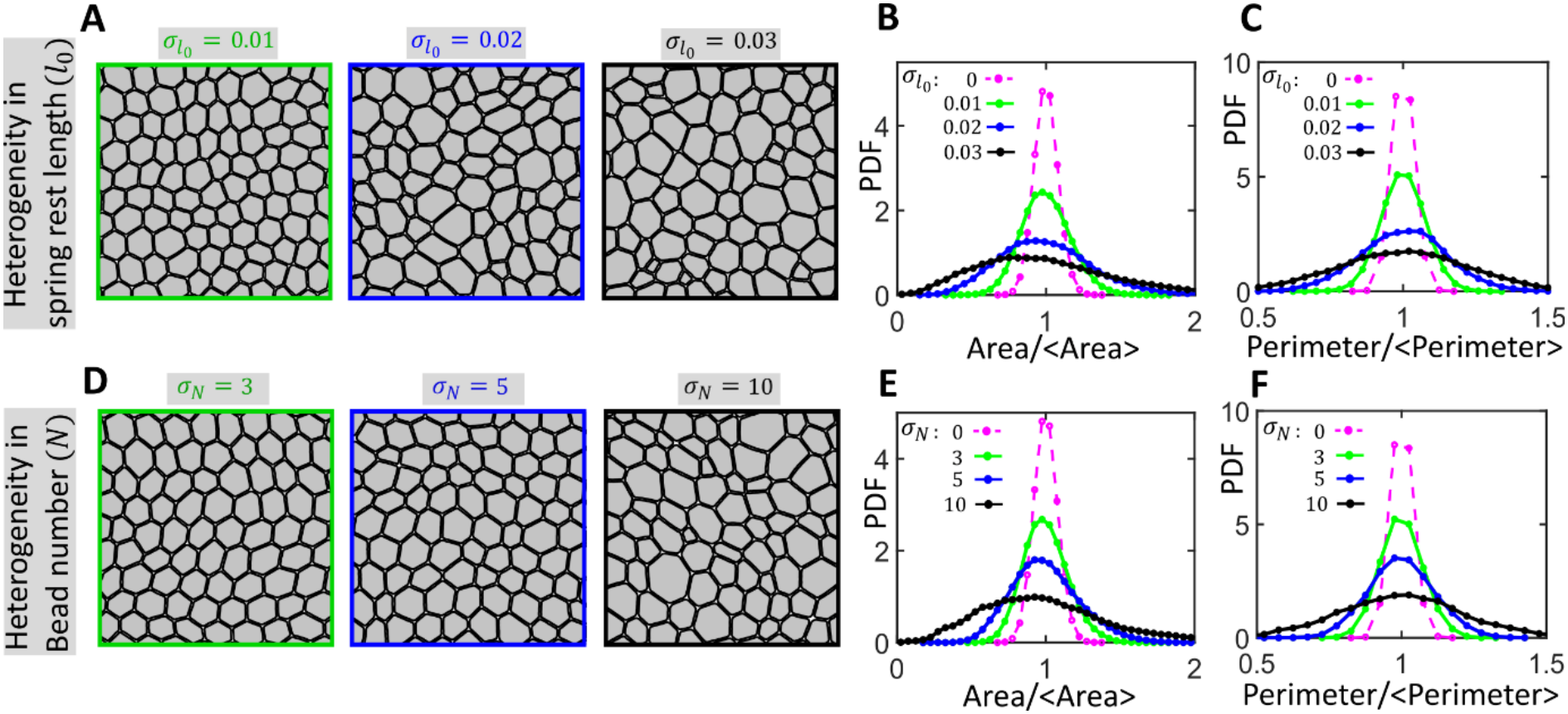
Effect of cell-to-cell variability in mechanical parameters on tissue architecture. Varying standard deviations (*σ_l_*_0_ and *σ_N_*) in the model parameters corresponding to (A) spring rest length (*l*_0_) and (D) bead number (*N*) generates heterogeneous cells in the tissue. Broadening in normalized area and perimeter distributions emerges with increase in *σ_l_*_0_ (B-C), and *σ_N_* (E-F). The normalization in area and perimeter is performed by dividing with their mean values. Model parameters: < *l*_0_ >= 0.14, *N* = 50, *K_s_* = 120, *P* = 25 (panels A-C); *l*_0_ = 0.14, < *N* >= 50, *K_s_* = 120, *P* = 25 (panels D-F). Other parameters: see Table S1.

### Quantitative morphological descriptors of cells and tissues can distinguish and constrain the underlying sources of mechanical variability

Having identified the possible sources of cell-scale variability that drive tissue-scale geometric heterogeneity, we next use our mechanistic model to quantitatively compare the architecture of young and aged RPE with simulated tissues. The RPE cross section (Fig. 1A) resembles a tightly packed foam-like structure, where the normalized cell area (Area/<AREA>) follows a generalized *k*-gamma distribution (Fig. 4A-B) as previously reported in foam^52^, granular material^53^, and in other confluent tissues such as Drosophila wing disc, and MDCK monolayer^24,54^. The *k*-gamma distribution is given by: 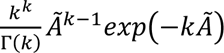, where 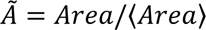. Fitting this distribution to the experimental data yields best-fit *k* values of 16.9 ± 3.5 and 10.2 ± 3 for young and aged human RPE, respectively (Fig. 4A, B). The decrease in *k* with age indicates an increase in structural heterogeneity.

**Figure 4.**
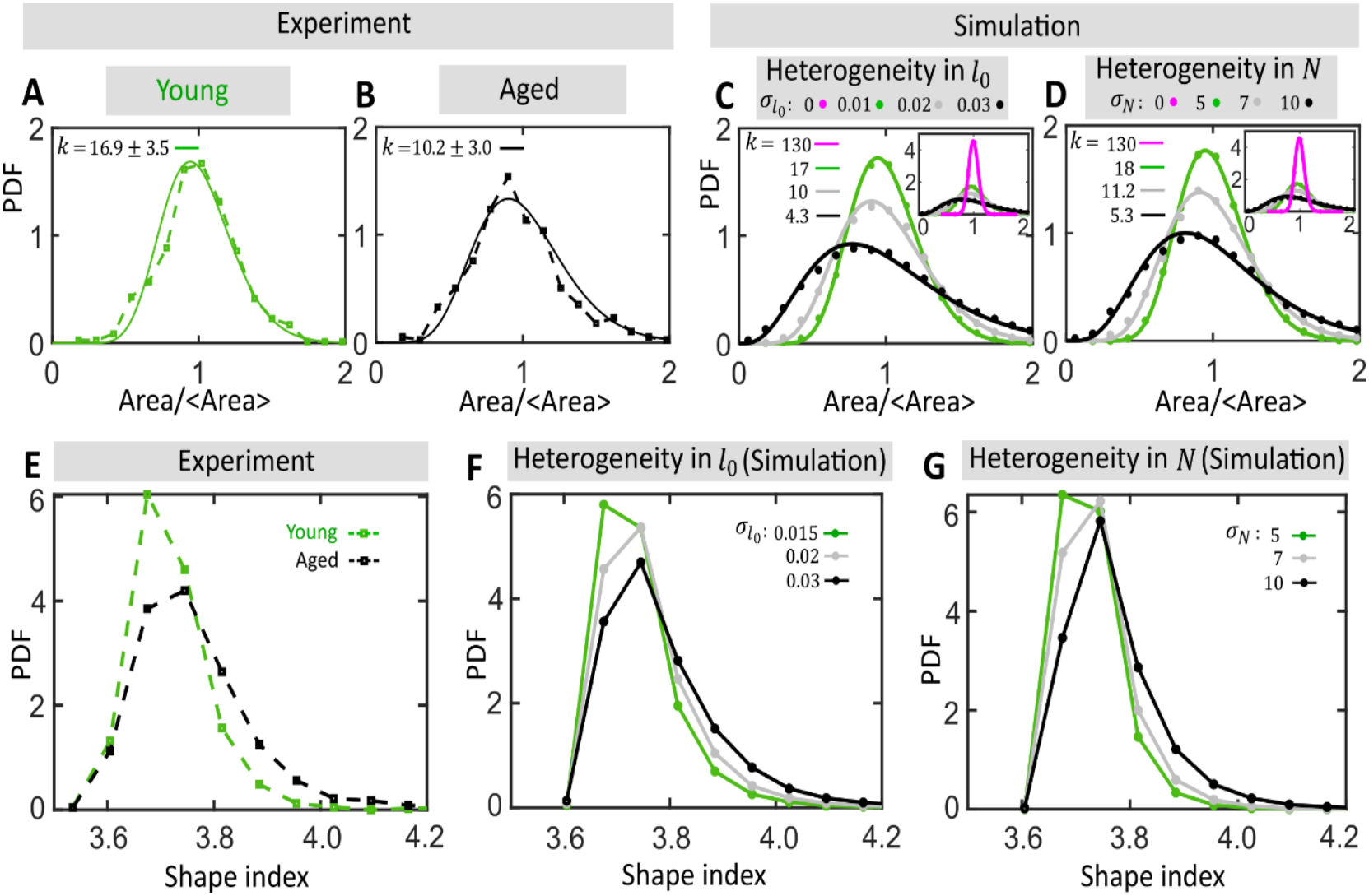
Parameterizing young and aged human RPE data using a mechanistic model. (A–B) Experimental normalized cell area distributions fitted using *k*-Gamma distributions: 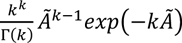, where 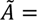 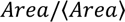. (C–D) Simulation model parameters identified to reproduce similar *k*-Gamma distributions by varying the *σ_l_*_0_ and *σ_N_*. (E) Shape index distribution for aged RPE shifts towards higher shape indices compared to young RPE. (F-G) Simulated tissues with increasing *σ_l_*_0_ (F) and *σ_N_* (G) produce similar change in shape index distribution. Note that the range of shape indices for the simulated tissues closely match with that of the RPE data. Number of cells analyzed: n=584 (young) and n=330 (aged) (A-B, E). The experimental data is extracted from Bhatia et al.^4^. Model parameters: < *l*_0_ >= 0.14, *N* = 50, *K_s_* = 120, *P* = 25 (panels C, F); *l*_0_ = 0.14, < *N* >= 50, *K_s_* = 120, *P* = 25 (panels D, G). Other parameters: see Table S1.

To compare these experimental results with our simulations, we measure the best-fit *k* values in simulated tissues with imposed cell-to-cell variability in *l*_0_ (Fig. 4C) and *N* (Fig. 4D). Interestingly, in both cases, *k* decreases with increasing mechanical variability (*σ_l_*_0_ or *σ_N_*), consistent with the age-associated trend observed in human RPE. Moreover, the *k* values obtained from simulations fall within the range measured in human RPE, providing quantitative support for our hypothesis that cell-to-cell variability in these mechanical parameters contributes to tissue-scale geometric heterogeneity.

Notably, even in simulations with *σ_l_*_0_ or *σ_N_* = 0, where no additional cell-to-cell variability is imposed in the mechanical parameter, the resulting tissues exhibit a finite degree of structural heterogeneity, characterized by a *k* value of 130 (Fig. 4C (inset), D (inset), magenta curve). However, the youngest human RPE samples (age less than 45 years) exhibit a lower *k* value, indicating greater structural heterogeneity than the *σ_l_*_0_ or *σ_N_* = 0 simulation baseline. This suggests that young RPE already possesses an inherent degree of cell-to-cell heterogeneity, even before the more pronounced structural disorder associated with aging emerges.

To constrain our parameters even further, we measure another widely used cell-scale morphological quantity, known as shape index^21,24,36^, a dimensionless measure of cell geometry defined as the ratio of cell perimeter to the square root of cell area (see SI Text). Notably, the shape index increases as a polygonal shape becomes more asymmetric^24,30,36^. Analyzing published experimental data of human RPE, we find that the shape index distribution shifts towards higher values in aged RPE compared to young RPE (Fig. 4E), indicating increased cell-shape irregularity with aging. Interestingly, increasing both *σ_l_*_0_ and *σ_N_* produces similar shifts in the shape index distributions in our simulations (Fig. 4F, G). Furthermore, the range of shape index values obtained in simulations is comparable to that observed in experimental RPE, providing further support for the validity of our model parameter ranges.

Next, we investigate the how tissue-scale organization in RPE changes with aging. To quantify local hexagonal order, we calculate the sixfold bond-orientational order (*ψ*_6_)^46,55,56^ which measures the orientational symmetry of a cell’s neighbors (see SI text). A cell has *ψ*_6_= 1 when its neighbors are arranged with perfect hexagonal symmetry, whereas *ψ*_6_ approaches zero when the neighboring cells lack orientational order. We first compare the spatial distributions of *ψ*_6_ in young and aged human RPE (Fig. 5A). Young RPE exhibits a greater prevalence of cells with high sixfold order, whereas aged RPE displays more spatially disrupted local hexagonal organization.

**Figure 5.**
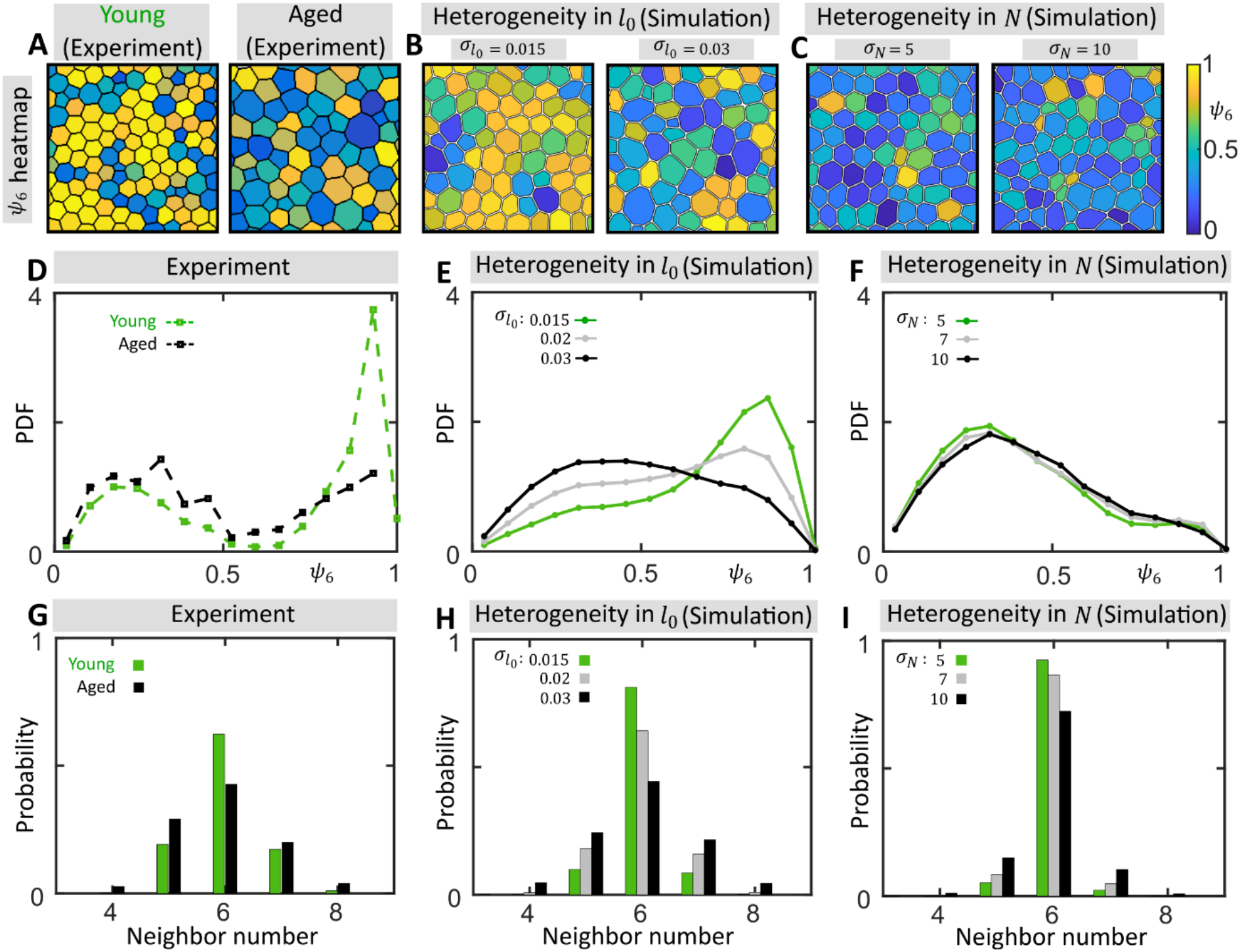
Constraining the sources of underlying variability by tissue-scale morphometrics. (A–C) Tissue morphology is characterized by the colormap of local six-fold bond-orientational order parameter, *ψ*_6_, and the corresponding *ψ*_6_ distributions (D-F). The increase in *σ_l_*_0_ gradually distorts the six-fold orientational symmetry (B, E) as observed in the RPE data with aging (A, D). (G–I) Neighbor number distributions in experimental (G) and simulated tissues (H-I). Simulated tissue morphologies are obtained by varying the standard deviations of *l*_0_ and *N*. Number of cells analyzed: n=584 (young) and n=330 (aged) (D, G). The experimental data is extracted from Bhatia et al.^4^. Model parameters: < *l*_0_ >= 0.14, *N* = 50, *K_s_* = 120, *P* = 25 (panels B, E, H); *l*_0_ = 0.14, < *N* >= 50, *K_s_* = 120, *P* = 25 (panels C, F, I). Other parameters: see Table S1.

To determine which sources of mechanical variability can reproduce these age-associated changes, we compare the simulated tissues with cell-to-cell variability in *l*_0_ and *N*. The corresponding variability strengths are selected by quantitatively comparing the simulated cell-area distributions with those of young and aged RPE (Fig. 4A–D). The resulting *ψ*_6_ colormaps reveal that increasing variability in *l*_0_ produces a disruption of local hexagonal order similar to that observed in aged RPE (Fig. 5B). In contrast, increasing variability in *N* produces little apparent change in local neighbor symmetry, with the tissue largely retaining its sixfold organization (Fig. 5C).

We further quantify these differences by examining the distributions of *ψ*_6_ across the tissue. Young RPE exhibits a greater fraction of cells with *ψ*_6_ values close to 1 than aged RPE (Fig. 5D), consistent with the spatial patterns observed in the colormaps. Increasing variability in *l*_0_ reproduces this age-associated shift towards lower orientational order (Fig. 5E), whereas increasing variability in *N* produces little change in the *ψ*_6_ distribution (Fig. 5F).

Finally, we examine the distribution of cell neighbor numbers as another measure of tissue topology. The neighbor-number distribution changes substantially between young and aged RPE (Fig. 5G): aged tissues exhibit a reduced fraction of six-neighbor cells and increased fractions of cells with five or seven neighbors, indicating an increase in topological defects. Notably, increasing variability in *l*_0_ reproduces this shift in the neighbor-number distribution (Fig. 5H), whereas variability in *N* produces little change, with most cells retaining six neighbors (Fig. 5I).

Together, these results show that different sources of cell-scale mechanical variability have distinct effects on tissue-scale organization. In particular, variability in *l*_0_ reproduces the age-associated changes in local orientational order and tissue topology, whereas variability in *N*, despite reproducing cell-area heterogeneity, has comparatively little effect on these measures of tissue organization.

## DISCUSSION

In this study, we investigate how cell-to-cell variability in cellular mechanical properties can contribute to age-associated remodeling of human RPE architecture. Our analysis of human RPE images reveals increased heterogeneity in cell geometry with aging, characterized by broader cell-area and perimeter distributions, increased cell-shape asymmetry, and altered cellular packing and neighbor organization. Using a bead–spring model that explicitly incorporates junctional mechanical units, we demonstrate that such tissue-level heterogeneity can emerge from increasing variability in cell-scale mechanical properties, even without corresponding changes in their mean values. In particular, variability in junctional protein-related parameters, associated with their accumulation and their contractility, produces substantial broadening of cell-area and perimeter distributions, whereas variability in intracellular pressure and spring stiffness has comparatively limited effects. Importantly, the cell-area distributions, shape index, and tissue organization in simulated tissues with increased variability in junctional protein-related parameters capture several features observed in aged human RPE. Furthermore, by quantifying tissue-scale symmetries, we reveal that the variability in junctional proteins associated contractility appear to be the most dominant cause to the observed tissue-scale heterogeneity in aged RPE. These findings highlight cell-to-cell mechanical heterogeneity as a potentially important contributor to age-associated changes in tissue architecture.

Our model provides a way to explore how such molecular variability translates into tissue-level phenotypes. Interestingly, variability in junctional protein related parameters broadens the distribution of cell area/perimeter but while variability in stiffness and pressure do not produce a comparable broadening in cell area/perimeter. This suggests that different mechanical properties may have distinct signatures at cell-level and tissue-level morphological descriptors. An important next step is to establish how age-associated changes in junctional protein abundance or organization could alter these morphological descriptors. For example, changes in the spatial organization or assembly of junctional proteins could be represented by changes in *l*_0_, providing a potential link between molecular remodeling during aging and emergent tissue architecture.

An important question arising from our model is what biological mechanisms could give rise to cell-to-cell variability in mechanical properties. One potential molecular source is variation in the expression and organization of junctional proteins, including NMII and cell-cell adhesion molecules such as cadherins. Differences in protein abundance across individual cells could translate into variations in junctional contractility and adhesion, ultimately influencing tissue architecture. In addition, aging has been associated with increased transcriptional noise and cell-to-cell variability in gene expression^57^, potentially providing a mechanism for the emergence of mechanical heterogeneity in aging epithelia. Thus, age-associated changes in the expression and organization of junctional proteins may contribute not only to shifts in average mechanical properties but also to increasing variability across cells.

More broadly, our results suggest that quantitative measurements of cell and tissue morphology can be used to constrain the underlying molecular and mechanical properties that govern tissue organization. In addition to predicting tissue architecture from known molecular parameters, our framework addresses an inverse problem: can experimentally measured distributions of cell area, perimeter, and other architectural descriptors reveal the molecular sources of mechanical variability? By comparing model predictions with epithelial morphological data across age and disease states, this approach could help identify which mechanical properties, and which forms of cell-to-cell variability, are most consistent with observed tissue remodeling.

## ACKNOWLEDGEMENTS

This work was supported by the Personalize Healthcare Technology (PHT 180) supplemental funds and Rochester Institute of Technology start-up funds (SR, JB, and LM). DD acknowledges the financial support from ANRF (project number: ANRF/ARGM/2025/001984/TS) and IISER Kolkata. We also thank the members of the research groups led by LM, DD, and SE for their valuable contributions and support.

## Supplementary Information

### S1. SIMULATION METHODS

#### MODEL

##### Single cell-level forces

We model a single cell as a closed loop of *N* beads connected by elastic springs with stiffness *K_s_* and spring rest length *l*_0_ (see Fig. S1, Fig. 1D (main text)). For any *α*-th cell, each bead experiences tangential tension forces due to the two adjacent neighbor springs, and a cytoplasmic pressure force, *Pl*_0_, directed outward-normal to the line tension of the given spring. The intracellular force on the *i*-th bead of *α*-th cell is as follows:

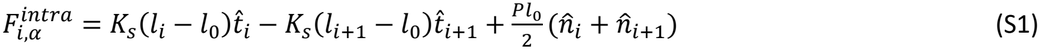

Here, *l_i_* is the bond length between *i*-th and (*i* − 1)-th beads, and *l_i_*_+1_ is the bond length between (*i* + 1)-th and *i*-th beads, respectively. Also, *t̂_i_* and *t̂_i_*_+1_ are the tangential unit vectors, and *n̂_i_* and *n̂_i_*_+1_ are the corresponding outward unit vectors perpendicular to *t̂_i_* and *t̂_i_*_+1_, respectively (see Fig. M1). The first two terms represent the total spring-tension force, and the third term represents the outward pressure force on the *i*-th bead.

##### Cell-to-cell variability in mechanical parameters

We introduce cell-to-cell variability in the cell-scale mechanical parameters *N*, *l*_0_, *K_s_*, and *P*. We make each of these parameters, variable over different cells by choosing their values from a Gaussian distribution with a tuneable mean value and a tuneable standard deviation *σ* (Fig. 1D (main text)). Thus, the standard deviation *σ* determines the amount of imposed cell-to-cell variability. Generally, we make any one of the parameters vary over the cells at a time, to distinguish the effect of the variability in that particular parameter. Thus, the single cell-scale parameters are now function of the cell indices: *N*(*α*), *l*_0_(*α*), *K_s_*(*α*), and *P*(*α*), where *α* is the cell index. Thus the modified version of eq. S1 for *i*-th bead of *α*-th cell would be:

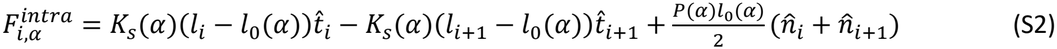

Notably, we denote *σ_l_*_0_, *σ_N_*, *σ_Ks_*, and *σ_P_* as the standard deviations of the Gaussian distribution to impose cell-to-cell variability in the parameters *N*, *l*_0_, *K_s_*, and *P* respectively.

##### Cell-cell interactions

The intercellular force due to cell-cell interactions consists of two parts: (i) the Hookean attractive force, that approximates the cell-cell adhesion through adhesive proteins (like E-cadherins), and (ii) the Hookean repulsion that prevents the cell-cell interpenetration. Two beads of two distinct cells would come under the force of adhesion or repulsion only when the Euclidean distance between them is below the cut-off range of the attractive or repulsive forces. The interaction force on the *i*-th bead of *α*-th cell due to the *j*-th bead of *β*-th cell is as follows:

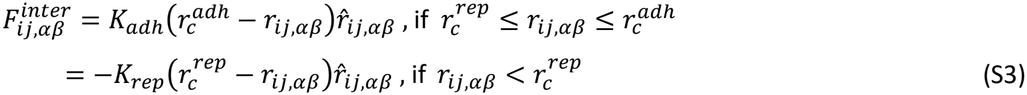

Where, 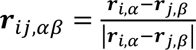 is the unit vector of the Euclidean distance between the two interacting beads. *K_ad_*_ℎ_ and 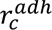 are the strength and cut-off range, respectively, for the attractive force, and *K_rep_* and 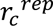 are those of the repulsive force.

Now, if we consider all the contributions from other cells within the interaction ranges, the total force of interaction on the *i*-th bead of the *α*-th cell would be:

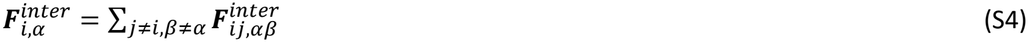

##### Equation of motion

In addition to the intracellular and intercellular forces, we model the beads as active Brownian particle (ABP) to mimic the biological noise. We incorporate a polarity vector 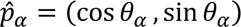 for every cell. In the direction of *p̂_α_*, each bead of a cell exerts a self-generated motility force of magnitude *cv*_0_, where *c* is the coefficient of viscous drag, and *v*_0_ is the self-propulsion speed. Thus, in each cell, all the beads have the same motility force, but the polarity direction differs from cell to cell. All together, the overdamped equation of motion for the *i*-th bead of the *α*-th cell is:

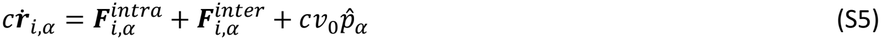

And, the unit polarity vector undergoes a rotational diffusion described as:

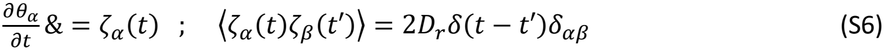

where, *ζ_α_*(*t*) is a Gaussian white noise with zero mean and variance 2*D_r_*, which specifies the timescale for reorientation of the polarity vectors as 1/*D_r_*. Notably, we keep the magnitude of *v*_0_ very low so that there is no large-scale propulsion of the cells.

Thus Eq. S5 and Eq. S6 are the governing equations of motion in our model.

##### Seeding the cells and initializing the simulation

We consider a system of 256 cells in a square box of size L = 46 units. We first seed the cell centres within the square box, choosing a nearly hexagonal lattice pattern, as we observe a closely hexagonal arrangement of the cells in young human RPE. We then choose a small initial radius for each cell to start with. In our simulation, the initial radius of each cell is taken as *a* ≈ 10 < *l*_0_ >. To avoid cell-cell overlap during the seeding of the cells, the minimum separation between two cell centres is chosen to be 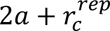. The cell centres are then checked to meet the criterion of lying inside the box and also have no overlap with already generated cells. If there is an overlap, the cell centre coordinates are generated repeatedly till the criteria are met. The *N* beads that make the cell boundaries are then positioned in an equidistant manner along the perimeter of each cell such that the spring length between successive beads is 2*πa*/*N*.

##### Numerical integration to obtain emerged tissue configurations

The bead positions are updated by numerically integrating Eq. S5 and Eq. S6 using the Euler-Maruyama method. The time step is 10^−3^and the total number of iterations is 10^6^. The simulations are carried out using a periodic boundary condition. We collect the data after 10^5^ iterations, up to the 10^6^ iterations time window, to measure all the structural observables.

##### Code details

The main simulation code well as codes for analysing the data are all written in FORTRAN 90. The subroutines to visualize the data and plotting are written in MATLAB.

### S2. EXPERIMENTAL IMAGE ANALYSIS

We first take the published human RPE tissue images and then feed them to our ML-based segmentation pipeline to extract the quantitative features from those images. For all the analyses, we exclude the cells that are near the boundary of the tissue images. Notably, for all the geometric quantities such as cell area, perimeter etc., we measure them in terms of pixels and then normalize by mean value to obtain a dimensionless measure.

### S2. MEASURED OBSERVABLES

#### Area fraction

The area fraction in our model can be calculated in the following two ways. First, the area fraction of the tissue monolayer at a particular time is given by

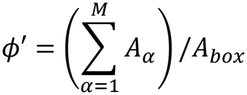

Here *A_α_* is the area of the *α*-th cell, *M* is the cell number, and *A_box_* = *L*^2^, is the area of the simulation box. This definition considers the beads as point particles. However, since we have a cut-off range of the repulsion interaction 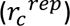, each bead can be treated as a disc of diameter 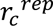, contributing a factor of 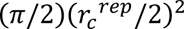 to the single cell area. Thus, according to this factor, we can have the corrected value of the area fraction given by

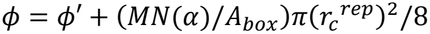

Here *N*(*α*) is the bead number for *α*-th cell.

#### Shape index

The cell shape index is defined for each cell as Shape index=Perimeter/√Area. This is a dimensionless quantity that measures how much asymmetric a polygonal shape is. For a circle, its value is 3.54; for a hexagon, 3.72, and for a pentagon, 3.81. Thus, the shape index value is increasing with increase in asymmetry in the polygon.

#### Neighbor number

By definition, the number of cells with which a particular cell is ‘in contact’, is the neighbor number of that particular cell. Now, in our model, a particular cell, say the *α*-th cell, would be ‘in contact’ with the *β*-th cell and vice versa, if any two beads of the two cells come within the interaction ranges, either 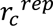 or 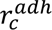. Thus, the neighbor number of a particular cell at a particular time instant is the total number of cells that are interacting with it through either repulsion or adhesion. In the experimental images, we count the number of cells that are ‘in contact’ with a particular cell as its neighbor number.

#### Bond-orientational order parameter (*ψ*_6_)

In a 2D system, the local six-fold bond-orientational order parameter (hexatic order parameter) for particle or cell *i*is defined as

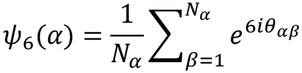

Where, *N_α_* is the number of neighbors of cell *α*; *θ_αβ_* is the angle between a fixed reference axis (usually the x-axis) and the bond connecting cell *α* to its neighbor 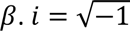is the imaginary unit. We finally measure the magnitude of the parameter as *ψ*_6_ = ∣ *ψ*_6_(*α*) ∣ for each cell.

Notably, *ψ*_6_ = 1 for perfect local hexagonal packing, and *ψ*_6_ = 0 for disordered neighborhood. Thus, intermediate values indicate partial six-fold order in the cell packing.

## S3. SUPPLEMENTAL TABLE

**Table S1.**
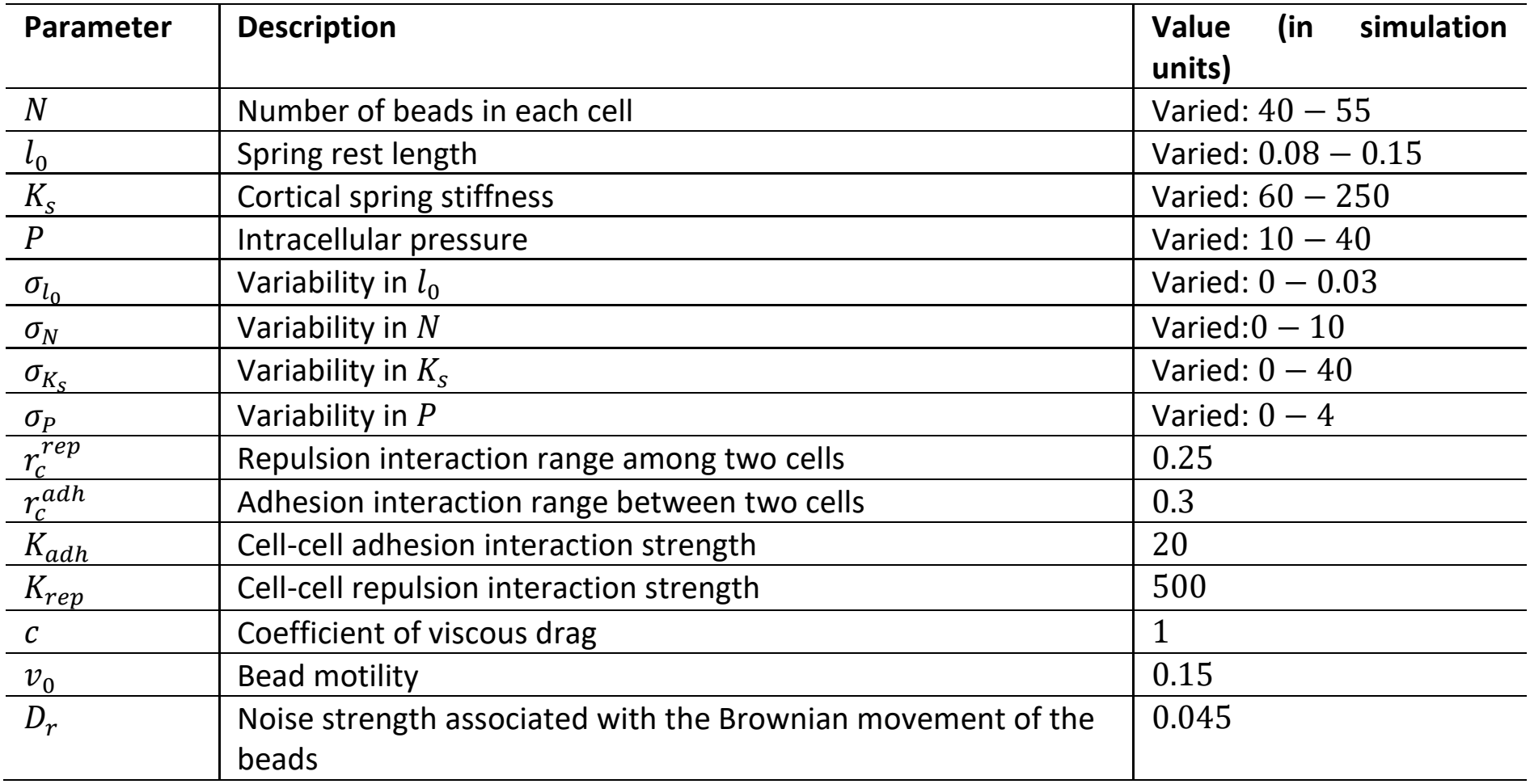
List of system parameters.

| **Parameter** | **Description** | **Value (in simulation units)** |
|---|---|---|
| *N* | Number of beads in each cell | Varied: 40 − 55 |
| *l*<sub>0</sub> | Spring rest length | Varied: 0.08 − 0.15 |
| *K*<sub>*s*</sub> | Cortical spring stiffness | Varied: 60 − 250 |
| *P* | Intracellular pressure | Varied: 10 − 40 |
| *σ*<sub>*l*<sub>0</sub></sub> | Variability in *l*<sub>0</sub> | Varied: 0 − 0.03 |
| *σ*<sub>*N*</sub> | Variability in *N* | Varied:0 − 10 |
| *σ*<sub>*K*<sub>*s*</sub></sub> | Variability in *K*<sub>*s*</sub> | Varied: 0 − 40 |
| *σ*<sub>*P*</sub> | Variability in *P* | Varied: 0 − 4 |
| *r*<sub>*c*</sub><sup>*rep*</sup> | Repulsion interaction range among two cells | 0.25 |
| *r*<sub>*c*</sub><sup>*adh*</sup> | Adhesion interaction range between two cells | 0.3 |
| *K*<sub>*adh*</sub> | Cell-cell adhesion interaction strength | 20 |
| *K*<sub>*rep*</sub> | Cell-cell repulsion interaction strength | 500 |
| *c* | Coefficient of viscous drag | 1 |
| *v*<sub>0</sub> | Bead motility | 0.15 |
| *D*<sub>*r*</sub> | Noise strength associated with the Brownian movement of the beads | 0.045 |

## S4. SUPPLEMENTAL FIGURES

**Figure S1.**
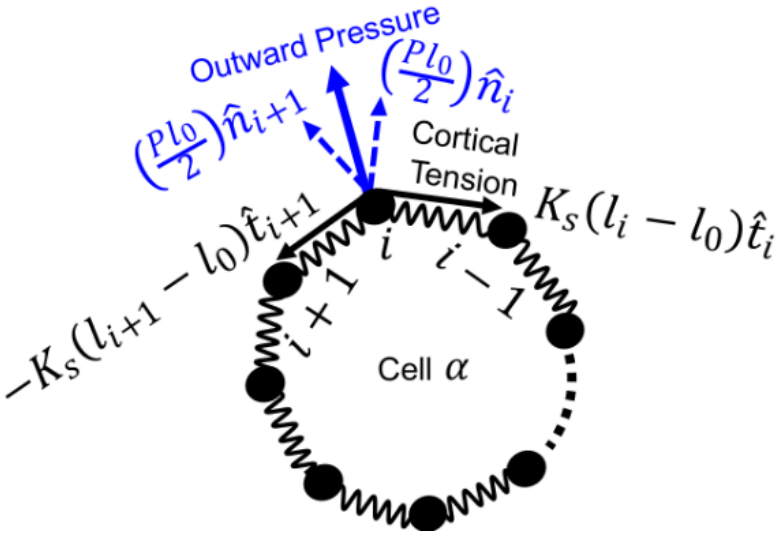
Mechanistic bead-spring model of a single cell. The force components due to the tangential spring tension are shown in black arrows. The blue arrows denote the normal components of the pressure force. The neighbors of the *i*-th bead are the (*i* – 1)-th and (*i* + 1)-th beads.

**Figure S2.**
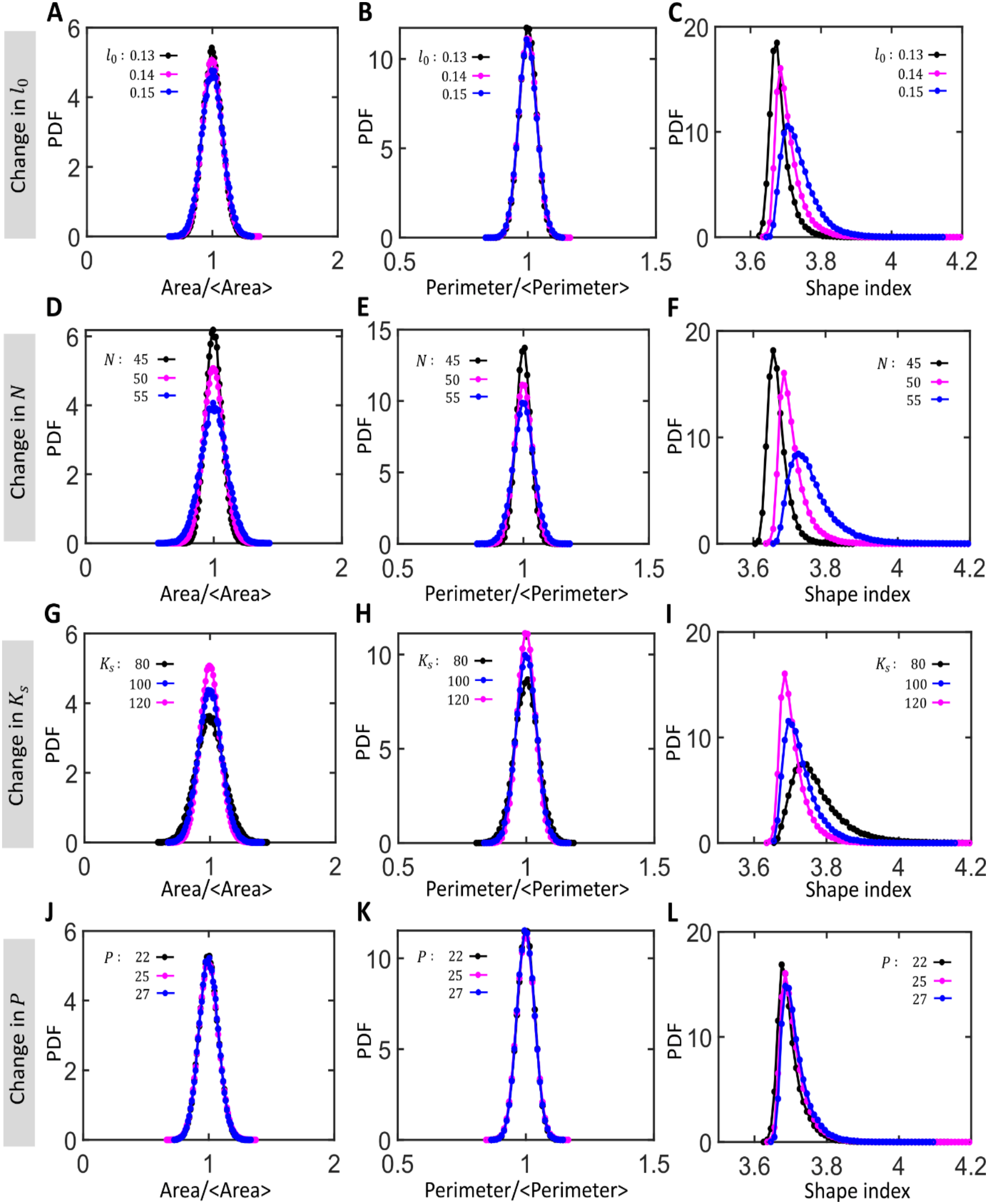
Varying the mean parameter values with no cell-to-cell variability leads to tissues with no significant heterogeneity. The simulated tissues do not show any significant broadening in normalized area and perimeter distributions, but shift in shape index distributions for the varying *l*_0_ (A-C), *N* (D-F), *K_s_* (G-I), and *P* (J-L). Model parameters: *l*_0_ = 0.14, *N* = 50, *K_s_* = 120, *P* = 25 (Note that one of these parameters are varied in panels A-C, D-F, G-I, and in J-L). Other parameters: see Table S1.

**Figure S3.**
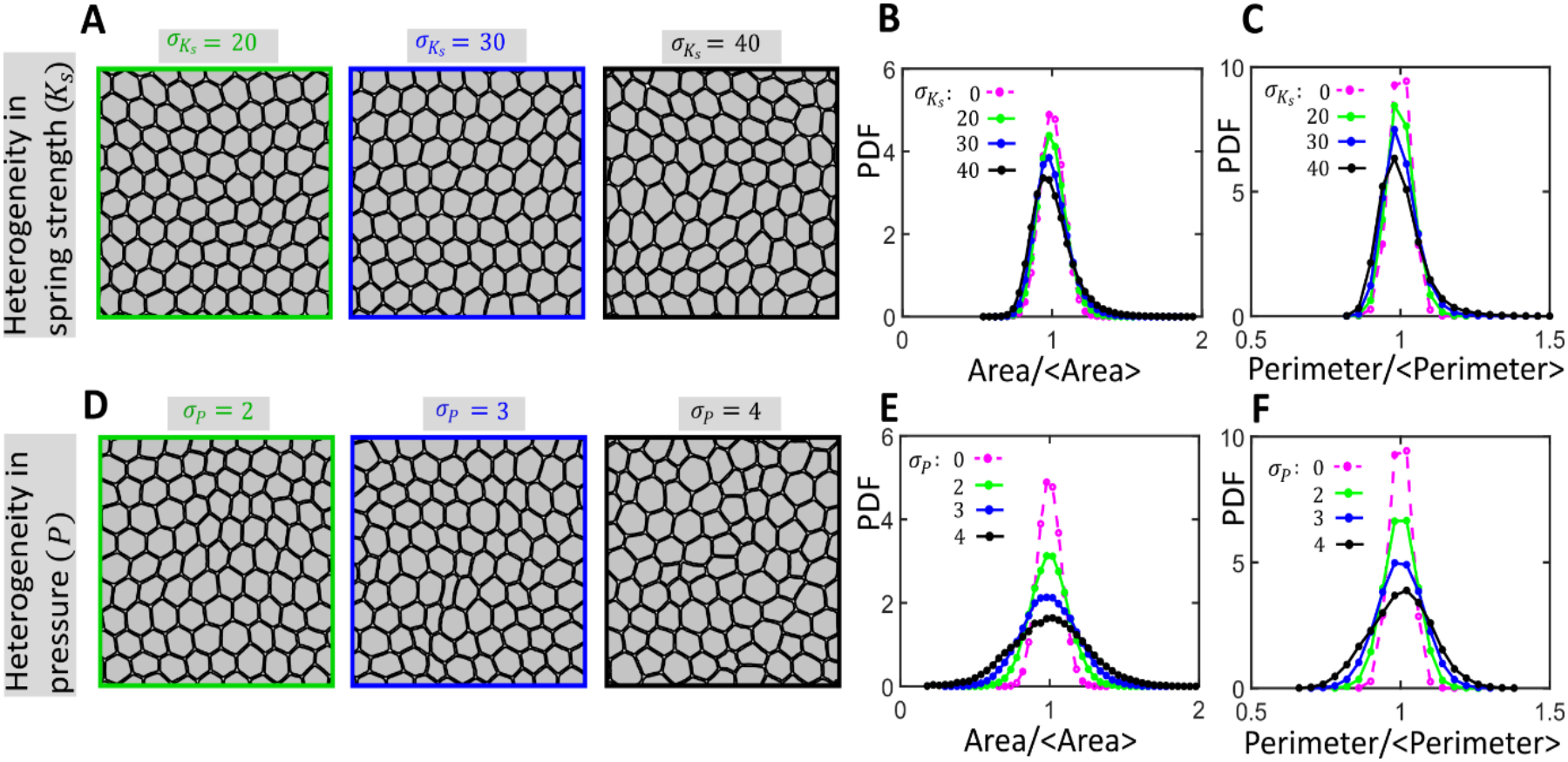
Effect of cell-to-cell variability in mechanical parameters on tissue architecture. Varying standard deviations (*σ_Ks_* and *σ_P_*) in the model parameters corresponding to (A) spring stiffness (*K_s_*) and (D) intracellular pressure (*P*) have lesser effect on emerged tissue heterogeneity. Less pronounced broadening in normalized area and perimeter distributions with increase in *σ_Ks_* (B-C), and *σ_P_* (E-F), compared to the effects of increase in *σ_l_*_0_, and *σ_N_* in Fig. 3. The normalization in area and perimeter is performed by dividing with their mean values. Model parameters: *l*_0_ = 0.14, *N* = 50, < *K_s_* >= 120, *P* = 25 (panels A-C); *l*_0_ = 0.14, *N* = 50, *K_s_* = 120, < *P* >= 25 (panels D-F). Other parameters: see Table S1.

